# Single-nucleus RNA sequencing of the human umbilical vein wall reveals coordinated suppression of translational programs in gestational diabetes

**DOI:** 10.64898/2026.12.05.771573

**Authors:** Yuran Zhu, Zhengmao Lin, Xiaoping Ruan, Ruiman Li, Yiqiao Wang, Jia Liu

**Author notes:** Corresponding author. Yiqiao Wang,. Jia Liu,. These authors contributed equally to this work and share first authorship (Yuran Zhu, Zhengmao Lin, Xiaoping Ruan).

## Abstract

**Introduction:** Gestational diabetes mellitus (GDM) exposes the developing fetal vasculature to chronic hyperglycemia, yet the human umbilical vein wall has not been mapped at single-cell resolution in GDM.

**Methods:** We performed droplet-based single-nucleus RNA sequencing of umbilical cords from three recurrent-GDM and three control pregnancies. After ambient-RNA decontamination, batch integration and doublet removal, we compared groups by donor-level pseudobulk differential expression, gene-set enrichment, cell–cell communication inference, ligand-activity analysis and human genetic evidence.

**Results:** The atlas comprises 67,546 nuclei across 16 cell types. The dominant signal was coordinated suppression of translational and ribosomal gene programs in five of six major vessel-wall compartments (normalized enrichment scores −2.7 to −3.8), validated by equal-depth downsampling, gene-family controls and donor-exclusion analyses. Compartment-specific programs included PDGFR-pathway activation in mural cells and a macrophage immunometabolic program featuring TCF7L2, a canonical type 2 diabetes risk locus with reported association with gestational diabetes. In venous endothelium, asparaginase ASPG was induced, TNF-receptor TNFRSF21 rose concordantly across donors, and TNFα–NFκB signaling was enriched; ligand-activity analysis nominated annexin A1 as the top mural-derived candidate signal. Inferred cell–cell communication roughly doubled in GDM, led by collagen, laminin and fibronectin pathways, and was stable under equal-size downsampling.

**Discussion:** GDM remodels the umbilical vein wall through coordinated suppression of translational programs with superimposed compartment-specific inflammatory and matrix programs. The venous endothelium showed the most consistent donor-level signals, and the TNFRSF21 and annexin A1 axes are candidates for tissue-level validation.

**Highlights:**

- Single-nucleus atlas of 67,546 nuclei resolves 16 umbilical vein wall cell types
- GDM suppresses translational and ribosomal programs across major wall compartments
- Venous endothelium induces TNFRSF21 and ASPG; annexin A1 is the top candidate ligand
- Cell–cell signaling doubles in GDM, led by collagen, laminin and fibronectin gains
- Macrophage TCF7L2 induction converges with human GDM genetic-risk loci

## 1. Introduction

Gestational diabetes mellitus (GDM) is among the most common metabolic complications of pregnancy, and its prevalence continues to rise. Beyond the immediate perinatal risks, children of GDM pregnancies carry elevated lifetime risk of obesity, type 2 diabetes and cardiovascular disease, consistent with developmental programming [1]. The fetal vasculature grows while bathed in the diabetic intrauterine environment, and endothelial dysfunction is thought to be an early and persistent lesion [1].

The umbilical vein delivers oxygenated, nutrient-rich blood from the placenta to the fetus, its endothelium continuously exposed to the metabolic and inflammatory abnormalities of the GDM milieu. Endothelial cells isolated from GDM cords retain pro-atherogenic and senescent phenotypes in culture, a standard model of hyperglycemic memory [2]. Transcriptomic studies of GDM fetal endothelium report altered cell-cycle control, mitochondrial dysfunction and oxidative stress [3], and direct comparisons show that GDM programs arterial and venous fetoplacental endothelium differently, with consequences for barrier function [4, 5]. Responses may further differ by fetal sex [6].

Single-cell studies of GDM have centered on the placenta [7, 8] or pan-organ maternal–fetal atlases [9], where bona fide endothelial cells are captured sparsely, on the order of tens of cells per sample, insufficient to resolve vessel-wall endothelial states. The umbilical vein wall itself, with its endothelial, smooth-muscle, pericyte, fibroblast and resident immune compartments, has not been mapped in GDM at single-cell resolution.

Here we profiled six human umbilical cords, three from recurrent-GDM pregnancies and three controls, by droplet-based single-nucleus RNA sequencing. The pipeline corrects for ambient-RNA contamination, batch effects, doublets and sex confounding, and combines pseudobulk differential expression, pathway enrichment, communication inference and ligand-activity analysis with human genetic evidence. We find coordinated suppression of translational programs across wall compartments as the dominant GDM signature, superimposed on compartment-specific inflammatory and matrix programs, with the venous endothelium showing the most consistent donor-level signal.

## 2. Materials and methods

### 2.1. Study participants and sample collection

Six umbilical cords were collected at delivery from three GDM-complicated and three uncomplicated control pregnancies. GDM was diagnosed by 75-g oral glucose tolerance test according to IADPSG criteria. All three GDM cases were recurrent (GDM in more than one pregnancy), a metabolically more severe phenotype. Clinical characteristics are summarized in Table 1. Fetal sex, inferred from transcriptomic data (XIST and Y-chromosome expression), agreed with the clinical record. Umbilical cords were collected under a protocol approved by the Ethics Committee of The First Affiliated Hospital of Jinan University (Approval number: KY-2025-095).

**Table 1.** Donor and sample characteristics.

| Sample ID | Group | Fetal sex | Key clinical information |
|---|---|---|---|
| NKXY01-a | Control | F | Premature rupture of membranes (PROM) |
| NSS02 | Control | M | Acute chorioamnionitis; maternal obesity (BMI 36.6) |
| MS25120001 | Control | M | Uncomplicated |
| hun-2 | GDM | M | GDM class A1 (diet-controlled); recurrent GDM |
| GDMWY02-a | GDM | F | GDM class A2 (insulin-treated); recurrent GDM |
| MS25120018 | GDM | F | GDM class A2, suboptimal control (highest OGTT values); recurrent GDM |

### 2.2. Single-nucleus RNA sequencing

A 15–20 cm segment was obtained from the placental root. The umbilical vein with associated wall was dissected from the Wharton’s-jelly side; nuclei were isolated from liquid-nitrogen-frozen tissue and processed on the droplet-based 10x Genomics Chromium 3’ platform. The annotation resolved a small epithelial (amnion) population (about 1% of nuclei; KRT19/KRT7/KRT8/KRT18-positive), consistent with minor amnion carry-over; because all differential expression is compartment-stratified pseudobulk, these nuclei do not enter vessel-wall comparisons. Amnion and erythroid nuclei were concentrated in single donors (537 of 609 amnion and 702 of 846 erythroid nuclei from the premature-rupture control NKXY01-a); the erythroid population is consistent with nucleated red-blood-cell precursors, which are present in fetal cord blood. The 144 arterial-like endothelial nuclei concentrated in one donor (139 from MS25120018), supporting an arterial carry-over interpretation; their small number precludes formal testing.

### 2.3. Pre-processing, quality control and doublet removal

Raw per-sample count matrices were processed in R with Seurat v5 [10]. Doublets were removed per sample with scDblFinder [11] (observed rate 7.2–14.4%). Outlier nuclei by gene count, UMI count or mitochondrial fraction were removed by per-sample median-absolute-deviation filtering (nmads = 5). Quality control retained 67,546 of 81,468 nuclei (17.1% removed); the median mitochondrial fraction was 0.46% (per-sample medians 0.29–0.74%), consistent with nuclear capture.

### 2.4. Batch integration and cell-type annotation

Each sample was log-normalized, the 3,000 most variable features selected, and data scaled with regression of the per-nucleus mitochondrial fraction (0–19.6% across nuclei; per-sample medians were near-constant) before principal-component analysis (50 components). Samples were integrated with Harmony [12] on sample identity, followed by graph-based clustering and UMAP embedding. Cell types were annotated at clustering resolution 0.8 (swept 0.4–1.0) using canonical markers, cluster-level SingleR mapping [13] (Human Primary Cell Atlas and Blueprint/ENCODE references) and a custom vessel-wall marker panel, yielding 16 cell types across endothelial, mural/stromal, immune, blood, cycling and epithelial compartments, with two nuclei left unresolved. Integration quality was assessed with LISI [12] (iLISI 1.08 to 2.88 over samples; cLISI 1.09 over cell types). The top 20 marker genes per cell type (presto AUC) are provided in Table S2. Endothelial cells were subclustered to resolve venous, arterial-like and PALMD-expressing states; the PALMD-expressing state comprised 17 nuclei and was not tested formally.

### 2.5. Ambient-RNA decontamination and robustness analyses

Data audit revealed ubiquitous ambient-RNA contamination by smooth-muscle and endothelial transcripts (ACTA2, MYH11, TAGLN, MYL9, VWF, COL1A1) and hemoglobin genes (HBB, HBA1), the latter especially in the premature-rupture control. Ambient RNA in nucleus suspensions arises from nuclei ruptured during tissue homogenization, a process aggravated by the freeze–thaw of banked tissue, and from cytoplasmic and ribosomal transcripts associated with nuclear envelopes; in this smooth-muscle-dominated, previously frozen tissue the ambient pool is concentrated in a few highly expressed structural genes, so the removed fraction can be large in counts while involving relatively few genes. The decontX mixture model is suited to this setting because it deconvolves each nucleus into cluster-native and ambient components directly from the count matrix, without requiring an empty-droplet estimate of the ambient pool, and because such admixture is close to uniform across the nuclei of a given sample it compresses cell-type-specific log fold changes toward zero, so its removal is expected to reveal rather than create differential expression. Admixture is not, however, perfectly balanced between groups: mural transcripts remained detectable in a larger fraction of GDM venous endothelial nuclei after correction (Results), a between-group difference that the contamination-covariate model and the SoupX cross-check were designed to address. Ambient RNA was estimated and removed per sample with decontX [14], using the cluster structure as the cell-type prior (12.3–45.5% of counts removed per sample). Nuclei whose decontaminated library size fell to zero (2,224 nuclei, 3.3%) were excluded. For pseudobulk testing, decontaminated counts were rounded to integers and dispersion re-estimated. Because decontamination model choice can influence results, the venous-EC comparison was repeated with SoupX [15] (marker-based; per-sample contamination fractions 0.14–0.57), and effect sizes were compared genome-wide between the two corrections (Fig. S2D; Table S4).

### 2.6. Cell-type composition analysis

Per-sample cell-type proportions were compared between groups with propeller [16] (n = 3 per group), treated as exploratory given the sample size.

### 2.7. Pseudobulk differential expression and sensitivity analyses

For each cell type, decontaminated counts were aggregated into per-sample pseudobulk profiles and tested with DESeq2 [17] under the design ∼ fetal_sex + group. Log2 fold changes are reported as unshrunken maximum-likelihood estimates, which preserve small coordinated effects that shrinkage can over-attenuate at n = 3; ashr-shrunken estimates [18] are provided as a secondary column (log2FoldChange_ashr) in Table S3. Significance derives from the Wald test and enrichment ranks by the Wald statistic, so inferential conclusions are independent of the shrinkage estimator. Genes were tested when expressed at ≥1 count per million in at least two samples; cell types were tested only if represented by ≥20 nuclei per sample in ≥4 samples across both groups. Genes with Benjamini–Hochberg adjusted P < 0.05 were considered significant. Sensitivity analyses comprised exclusion of the control with chorioamnionitis and obesity (NSS02), leave-one-sample-out analysis with direction stability of each cell type’s DEGs as the metric, a contamination-covariate model (per-sample mean decontX contamination as a covariate), a stricter 50-nuclei-per-sample reliability audit flagging exploratory types, and equal-depth downsampling of pseudobulk libraries. The 20-nucleus threshold qualifies a type for testing; the 50-nucleus audit marks types with robust per-sample estimates (Table S4). A marker-based audit of small immune populations (NK, T and neutrophils) indicated residual ambient smooth-muscle and erythroid transcripts; their differential-expression results are provided in Table S3 flagged as exploratory, and hemoglobin genes were excluded from all downstream gene sets.

### 2.8. Gene-set enrichment analysis

For each tested cell type, genes were ranked by the DESeq2 Wald statistic and tested against Hallmark, Reactome and GO Biological Process collections (MSigDB [19]) with fgsea [20, 21] (gene sets of 15–500 genes; 10,000 permutations; Benjamini–Hochberg adjustment). The translational-suppression result was re-tested after equal-depth downsampling of pseudobulk libraries, after exclusion of each atypical control (NSS02, chorioamnionitis and obesity; NKXY01-a, premature rupture of membranes with the highest ribosomal fraction), and against gene-family controls (ribosomal proteins, translation factors, mitochondrial, long non-coding, collagen and smooth-muscle structural genes) to exclude a uniform compositional shift. Per-nucleus and pseudobulk ribosomal fractions were compared between groups as a technical-covariate audit.

### 2.9. Cell–cell communication

Ligand–receptor communication was inferred per group with CellChat v2 [22] on decontaminated normalized expression, using the full human CellChat database, triMean averaging and a minimum of 10 nuclei per cell type. To control for unequal nucleus numbers between groups, the comparison was repeated on 100 equal-size downsampling iterations, and 95% confidence intervals were obtained from the iteration distribution.

### 2.10. Ligand-activity analysis

NicheNet [23] ranked mural-derived ligands by their ability to predict the venous-EC response program against a venous-EC expressed background. The venous-EC response set was defined as the top 50 venous-EC genes with positive fold change ranked by Wald statistic (36 represented in the prior model; 2,208-gene background; 59 mural-expressed ligands tested). Following the authors’ recommendation, corrected area under the precision-recall curve (AUPR) was the primary metric, with Pearson correlation and AUROC secondary; the analysis is interpreted as an exploratory ranking.

### 2.11. Human genetics

Responsive genes were annotated with Open Targets [24] gene-centric genetic-association scores and gnomAD v4 loss-of-function constraint metrics (LOEUF, pLI) [25]. These aggregated annotations of known loci provide hypothesis-generating genetic context.

### 2.12. External validation

The translational-suppression signature was sought in an independent public dataset of high-glucose-cultured human umbilical vein endothelial cells (E-MTAB-13959), comparing ribosomal and translation-gene log2 fold changes against the genome-wide distribution.

### 2.13. Statistical analysis

Analyses were performed in R 4.4 and Python 3.11. Two-sided adjusted P < 0.05 (Benjamini–Hochberg) was the significance threshold unless stated otherwise. Effect-size concordance between model variants was quantified by Spearman correlation. Given three donors per group, all analyses are treated as hypothesis-generating.

## 3. Results

### 3.1. A single-nucleus atlas of the human umbilical vein wall

We profiled umbilical vein-wall nuclei from three recurrent-GDM and three control pregnancies (Table 1). After doublet removal, quality control and ambient-RNA decontamination, 67,546 nuclei were retained and integrated across donors (Fig. 1A, B; Fig. S1). Marker-based annotation resolved 16 cell types spanning all expected wall compartments (Fig. 1C; Table S2). Contractile smooth-muscle cells formed the largest compartment (Contractile SMC 1, 19,398 nuclei, 28.7%; Contractile SMC 2, 12,919, 19.1%), followed by FHL5-positive mural cells (12,974, 19.2%), which express the pericyte markers RGS5 and PDGFRB and constitute the wall’s pericyte compartment, venous endothelial nuclei (8,499, 12.6%), M2-like macrophages (4,540, 6.7%) and COL11A1-positive myofibroblasts (3,968, 5.9%). Smaller populations included neutrophils (1,392), TAGLN-high SMCs (951), erythroid cells (846), amnion-derived epithelial cells (609), T cells (523), NK cells (377), B cells (158), cycling cells (156), arterial-like endothelial cells (144) and CTHRC1-positive fibroblasts (90); two nuclei remained unresolved. Subclustering of the 7,544 endothelial nuclei passing subclustering quality control separated venous (7,396), arterial-like (131) and a 17-nucleus PALMD-expressing state. Cell-type proportions did not differ significantly between groups for any type (propeller, all FDR > 0.05; Fig. 1D), indicating that GDM remodels the wall transcriptionally rather than by overt compositional change.

**Figure 1.**
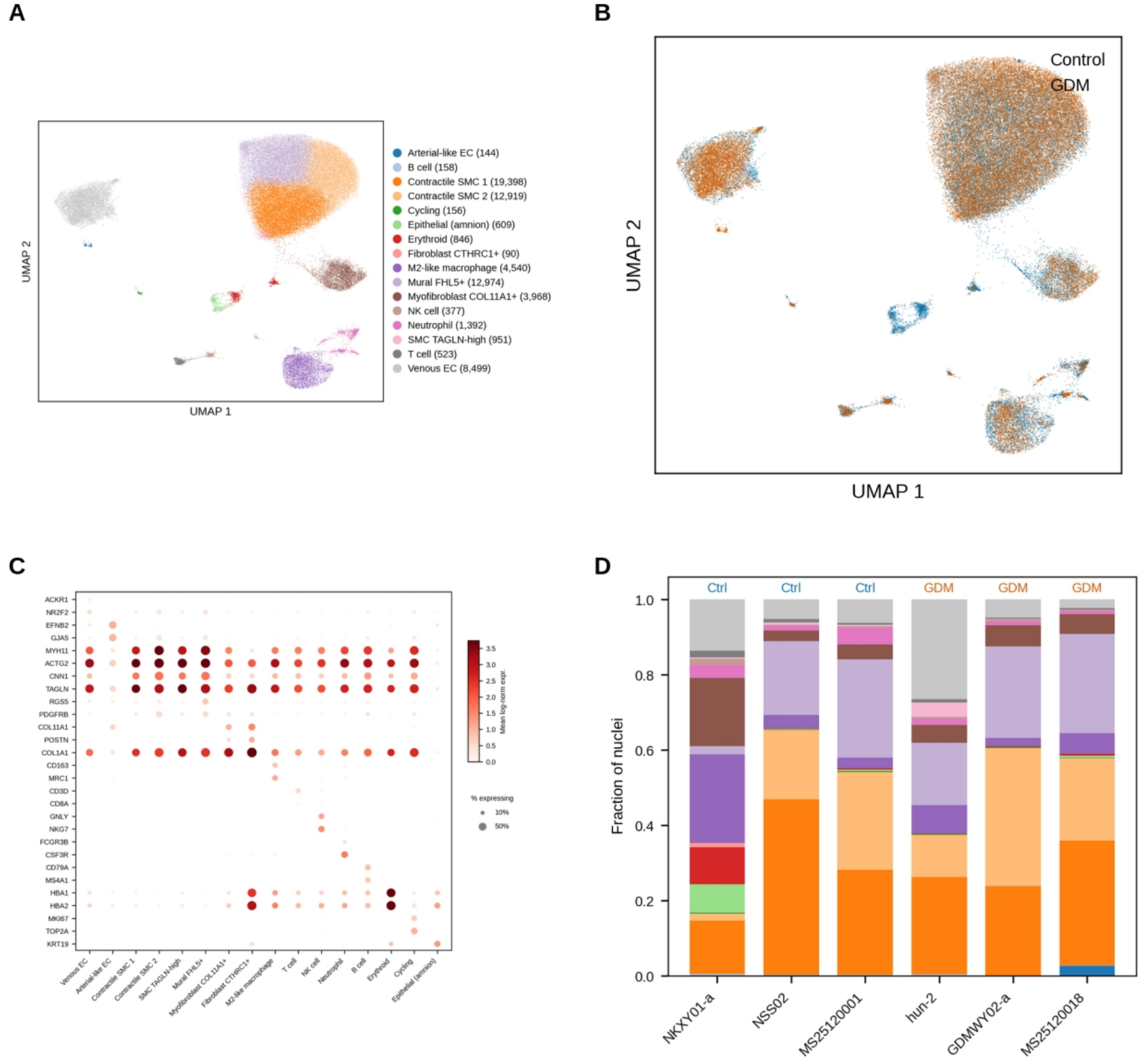
Single-nucleus atlas of the human umbilical vein wall. (A) UMAP of 67,546 nuclei colored by cell type (16 types plus two unresolved nuclei). (B) UMAP colored by group. (C) Marker-gene dot plot for the annotated cell types. (D) Per-sample cell-type proportions by group; no type differed significantly (propeller, all FDR > 0.05).

### 3.2. Multicellular differential-expression landscape

Twelve cell types passed the testing threshold (≥20 nuclei per sample in ≥4 samples) and were compared by pseudobulk DESeq2 with fetal sex as covariate (Fig. 2A; Table S3). Among the large vessel-wall populations, M2-like macrophages showed 58 differentially expressed genes (DEGs), mural FHL5+ cells 40, myofibroblasts 23, Contractile SMC 2 ten, venous EC two and Contractile SMC 1 one; cycling and erythroid populations yielded none. Results for small immune populations (NK, T and neutrophils) are flagged as exploratory (Methods; Table S3). The cross-type union comprised 300 genes after exclusion of hemoglobin genes.

**Figure 2.**
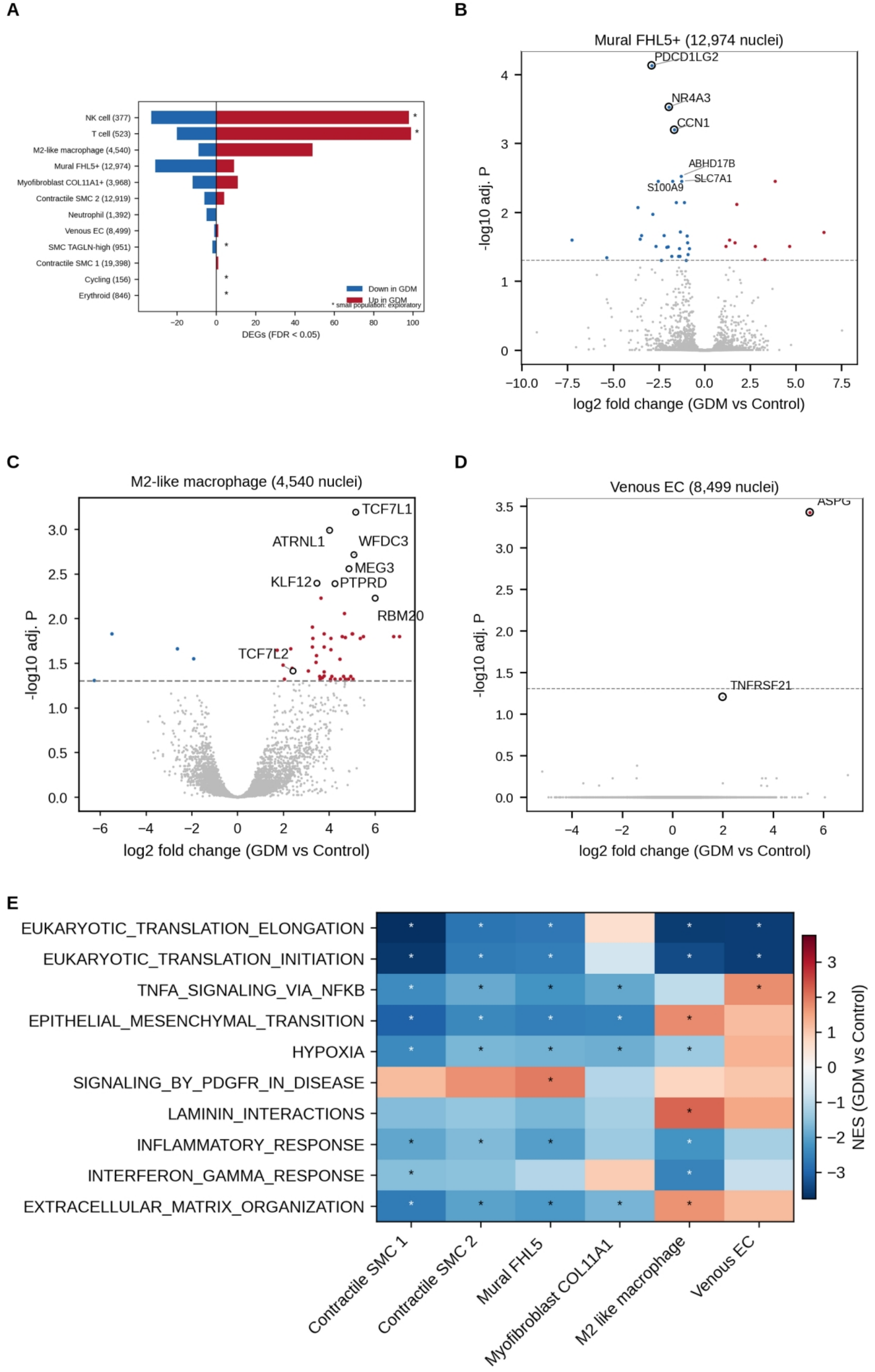
Multicellular differential-expression landscape. (A) Differentially expressed genes per cell type (FDR < 0.05; asterisks mark small populations reported as exploratory). (B–D) Volcano plots for mural FHL5+ cells, M2-like macrophages and venous EC. (E) Gene-set enrichment heat map (NES, GDM versus control) for selected Hallmark and Reactome pathways across the six major compartments; asterisks mark FDR < 0.05.

### 3.3. Coordinated suppression of translational programs across wall compartments

Gene-set enrichment across the six major populations revealed a coordinated suppression of protein-synthesis programs in GDM (Fig. 2E; Table S5). Reactome eukaryotic translation elongation was strongly negative in Contractile SMC 1 (NES −3.76, FDR 7.6 × 10⁻⁴⁷), M2-like macrophages (−3.57, 2.5 × 10⁻³⁵), venous EC (−3.55, 9.5 × 10⁻³¹), Contractile SMC 2 (−2.76, 1.7 × 10⁻¹¹) and mural FHL5+ cells (−2.70, 2.8 × 10⁻¹¹), with translation initiation showing the same pattern (NES −2.61 to −3.63). Leading-edge analysis confirmed coordinated down-regulation of ribosomal-protein and elongation-factor genes across compartments (Fig. 3B). The single exception was the COL11A1+ myofibroblast, which showed no suppression (NES +0.65, FDR 0.99).

**Figure 3.**
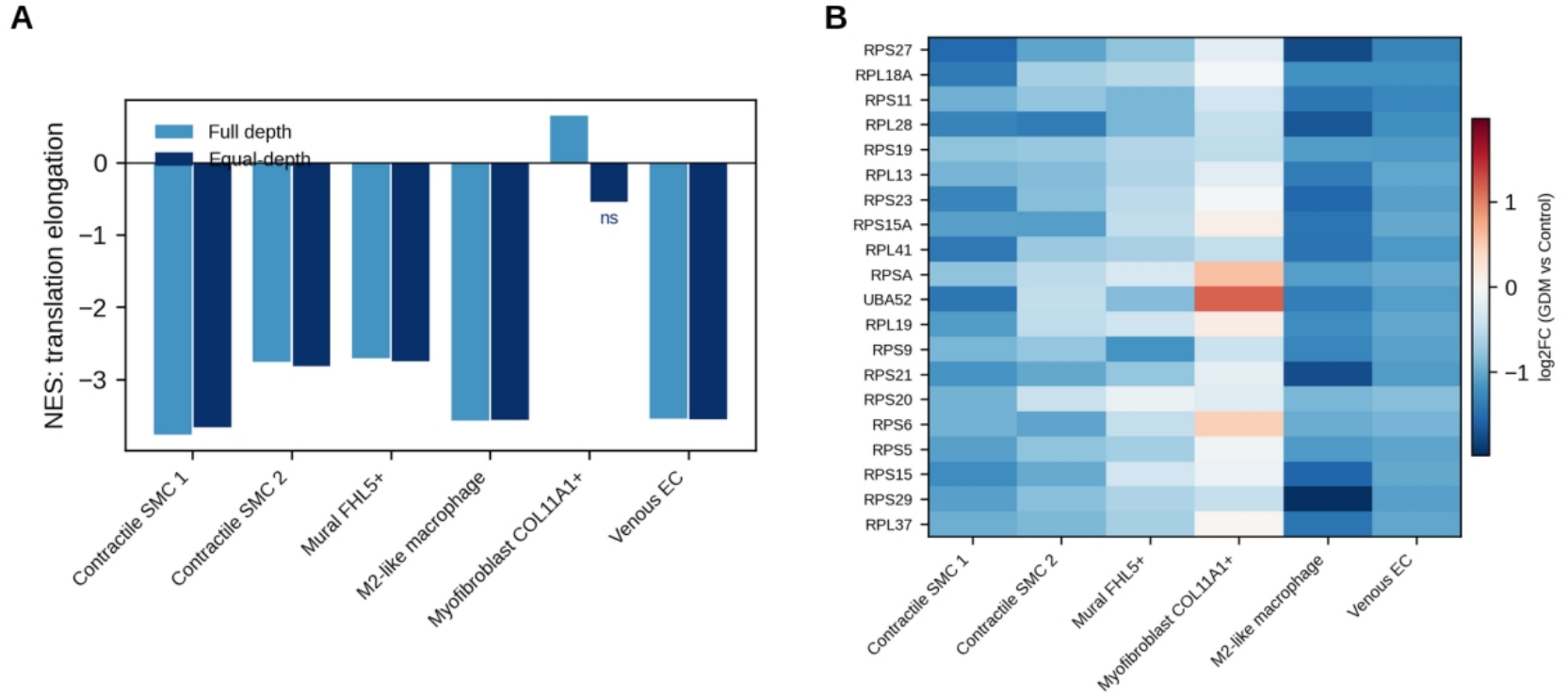
Multicompartment translational suppression. (A) Normalized enrichment scores for Reactome eukaryotic translation elongation at full and equalized library depth; ns, not significant. (B) Leading-edge ribosomal-protein and elongation-factor genes (log2 fold change) across the six major cell types.

Because GDM samples differ in sequencing depth, we re-tested the signature after equal-depth downsampling of pseudobulk libraries. The suppression persisted in all five responsive compartments (NES −2.75 to −3.66, FDR 4.0 × 10⁻¹² to 1.8 × 10⁻⁴⁰; Fig. 3A), excluding library-size artifacts as an explanation.

Two further audits addressed whether coordinated ribosomal-gene shifts could reflect a technical axis. First, per-sample technical covariates (gene and UMI counts, mitochondrial fraction, dissociation-stress scores) overlapped between groups (Table S1), and pseudobulk ribosomal fractions overlapped in every major compartment (Fig. S4A, B): in mural cells the group medians differed by 0.6% relative (0.839% versus 0.844%), where suppression was nonetheless significant (median ribosomal-protein log2FC −0.32, P = 1.1 × 10⁻⁸), and the fractions were slightly higher in GDM myofibroblasts, which showed no suppression. The near-flat mural fraction is compatible with gene-level suppression because the two quantities measure different things: the fraction is an aggregate mass share, whereas the fold changes are per-gene measurements relative to the median gene after size-factor normalization and sex adjustment. The enrichment signal is carried by a leading-edge subset of ribosomal genes, so the median ribosomal gene can fall while the family’s aggregate mass stays constant (Fig. 3B; Fig. S4D). Second, the suppression was gene-family specific: long non-coding RNAs (n > 1,200 per type) shifted upward and mitochondrial transcripts were unchanged in the same pseudobulks, excluding a uniform compositional shift (Fig. S4C). The signature also persisted at full strength after exclusion of the chorioamnionitis-affected control NSS02 (NES −3.0 to −3.6 across all five responsive compartments; Table S4). Exclusion of the PROM-affected control NKXY01-a, which carries the highest ribosomal fraction, left the suppression intact in Contractile SMC 1, SMC 2, macrophages and venous EC (NES −2.5 to −3.9 under a group-only design, in which the partially group-aliased sex covariate is omitted) but not in mural cells, whose component we therefore consider donor-sensitive. The myofibroblast exception was consistent across all analyses.

### 3.4. Compartment-specific programs in mural cells, macrophages and myofibroblasts

Mural FHL5+ cells showed 40 DEGs (31 down, 9 up), including down-regulation of the cationic amino-acid transporter SLC7A1 (log2FC −1.26, FDR 3.5 × 10⁻³) and the matricellular regulator CCN1, enrichment of PDGFR signaling in disease (NES +1.94, FDR 0.017) and a marked de-enrichment of epithelial–mesenchymal-transition genes (NES −2.58, FDR 6.4 × 10⁻¹³). M2-like macrophages showed 58 DEGs (49 up), including the diabetes-risk transcription factor TCF7L2 (+2.42, FDR 0.039), its paralog TCF7L1, the nuclear receptor RORA (+3.78) and PDE3A (+3.44); among collagen genes only COL19A1 (+4.62) reached significance, indicating that the collagen-induction signal is more modest at the transcriptional level than at the communication level (below). Myofibroblasts showed 23 DEGs, including the acute-phase gene SAA1 and SERPINE1. Contractile SMC 2 showed 10 DEGs, including CCN1 down-regulation shared with mural cells.

Effect sizes were robust across sensitivity analyses (Table S4; Fig. S2): genome-wide concordance after excluding the chorioamnionitis- and obesity-affected control NSS02 (Spearman ρ 0.85–0.92 across types), under a per-sample contamination covariate (ρ 0.63–0.99) and at equal library depth (ρ 0.68–0.88), with leave-one-sample-out direction stability for 390 of 391 DEG calls. For the venous-EC comparison, effect sizes were further concordant under an alternative decontamination model (SoupX): Spearman ρ 0.78 across the 17,017 genes tested in both corrections and 93.7% direction agreement among the 2,954 genes with |log2FC| ≥ 1, although FDR-level calls were model-dependent in both directions (Fig. S2D; Table S4). Pathway-level signals were more stable than individual FDR calls at this sample size, and we therefore emphasize effect sizes and pathway-level signals throughout.

### 3.5. Venous endothelium: amino-acid stress, TNF signaling and the annexin A1 axis

The venous endothelium, the compartment most directly exposed to the diabetic milieu, showed a focused response (Fig. 4). Two genes reached FDR significance: the asparaginase ASPG (log2FC +5.46, FDR 3.8 × 10⁻⁴) and the hemoglobin HBG1 (−4.51), the latter attributable to residual erythroid contamination. The TNF-receptor superfamily member TNFRSF21 rose in every GDM donor relative to all controls (+1.99, FDR 0.062; Fig. 4C). At the pathway level, TNFα–NFκB signaling was enriched (NES +1.76, FDR 1.8 × 10⁻³), while hypoxia and EMT gene sets were not significant. Convergent with ASPG induction, amino-acid-stress pathways were strongly suppressed, including the GCN2 (EIF2AK4) response to amino-acid deficiency (NES −3.38, FDR 2.0 × 10⁻²⁶), cellular response to starvation (−3.10) and selenoamino-acid metabolism (−3.32), together with the translational suppression described above. Subcluster analysis localized the response to two endothelial states rather than distributing it uniformly across the compartment (Fig. 4A); the two states were dominated by the diet-controlled GDM donor hun-2 (about 89% of their nuclei), indicating donor heterogeneity within the GDM group.

**Figure 4.**
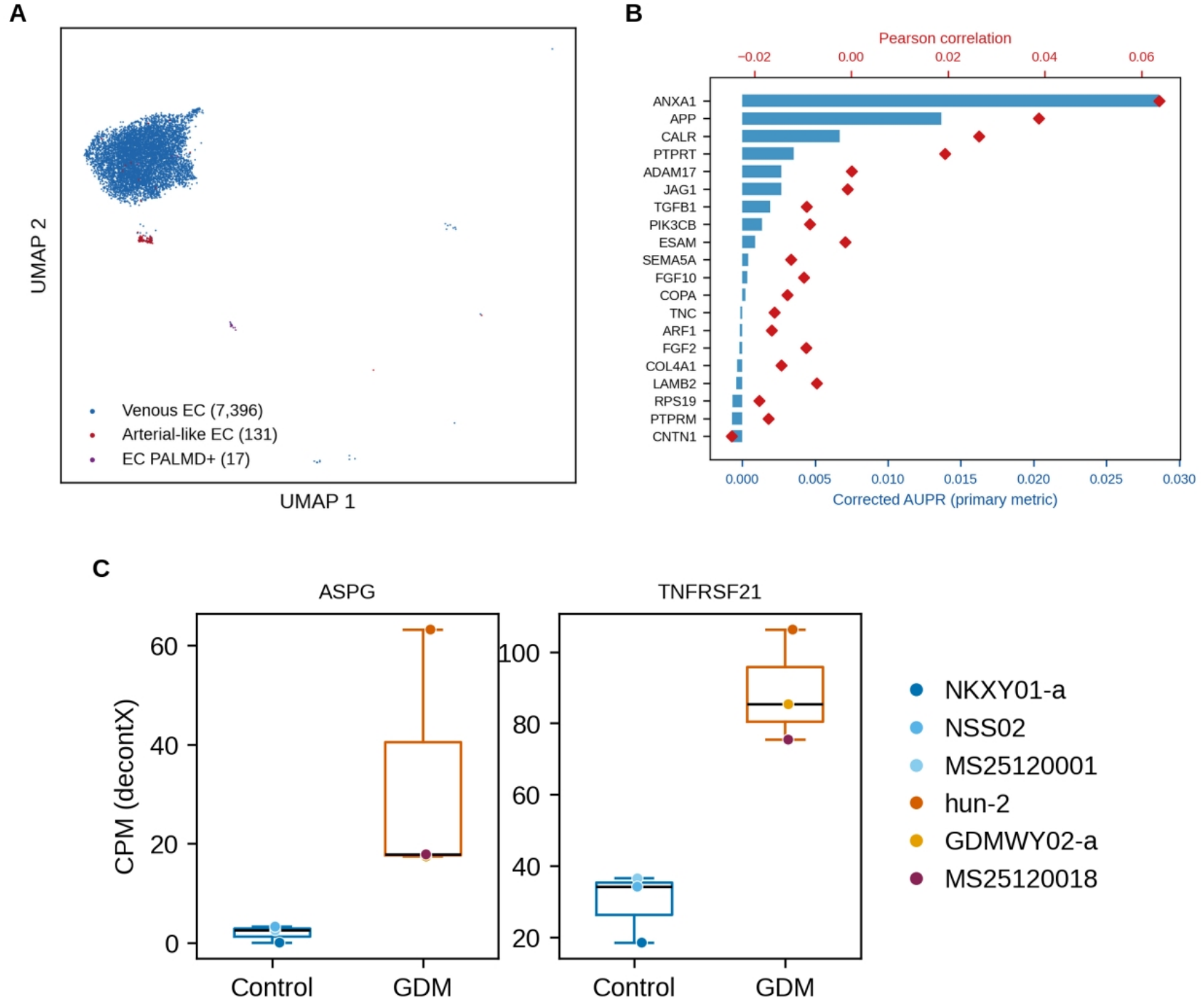
Venous-endothelial response. (A) Endothelial subclustering (venous, arterial-like, PALMD-expressing states). (B) NicheNet ligand-activity ranking for mural-derived ligands predicting the venous-EC response (corrected AUPR, primary metric; Pearson correlation, secondary). (C) Per-sample expression of ASPG and TNFRSF21 in venous EC (donor-colored).

Ligand-activity analysis nominated candidate upstream signals; because few venous-EC genes reached FDR significance, the response set was defined by fold-change ranking and includes individually non-significant genes (Methods). Within this exploratory ranking, annexin A1 (ANXA1) ranked first among 59 mural-derived candidate ligands (corrected AUPR 0.029, about twofold above the second-ranked APP; Fig. 4B; Table S7). Both venous-EC DEGs were retained when the chorioamnionitis-affected control was excluded but did not remain significant under the contamination covariate (Table S4). Under SoupX correction, the ASPG induction remained as large (log2FC +6.79) but did not reach significance, with larger standard errors after count removal, whereas TNFRSF21 reached FDR significance (+1.86, FDR 0.027; Fig. S2D).

### 3.6. Cell–cell communication roughly doubles in GDM

CellChat inference predicted a near-doubling of intercellular signaling in GDM: 4,049 versus 1,955 inferred interactions (2.07-fold) and 2.48-fold total information flow (Fig. 5A; Table S6). The gain was led by extracellular-matrix pathways: COLLAGEN (2.34-fold), LAMININ (3.26-fold) and FN1 (2.13-fold), with smaller adhesion families (ADGRG, NEGR, PTPRM, CD99) also increased (Fig. 5B). COLLAGEN signaling strengthened broadly across sender–receiver pairs rather than through a single interaction (Fig. 5C). Under 100 equal-size downsampling iterations controlling for cell-number differences, the increases remained stable (interactions 2.22-fold, 95% CI 1.97–2.41; information flow 2.80-fold, 2.56–3.06; COLLAGEN 3.04-fold, 2.70–3.42; Fig. 5D).

**Figure 5.**
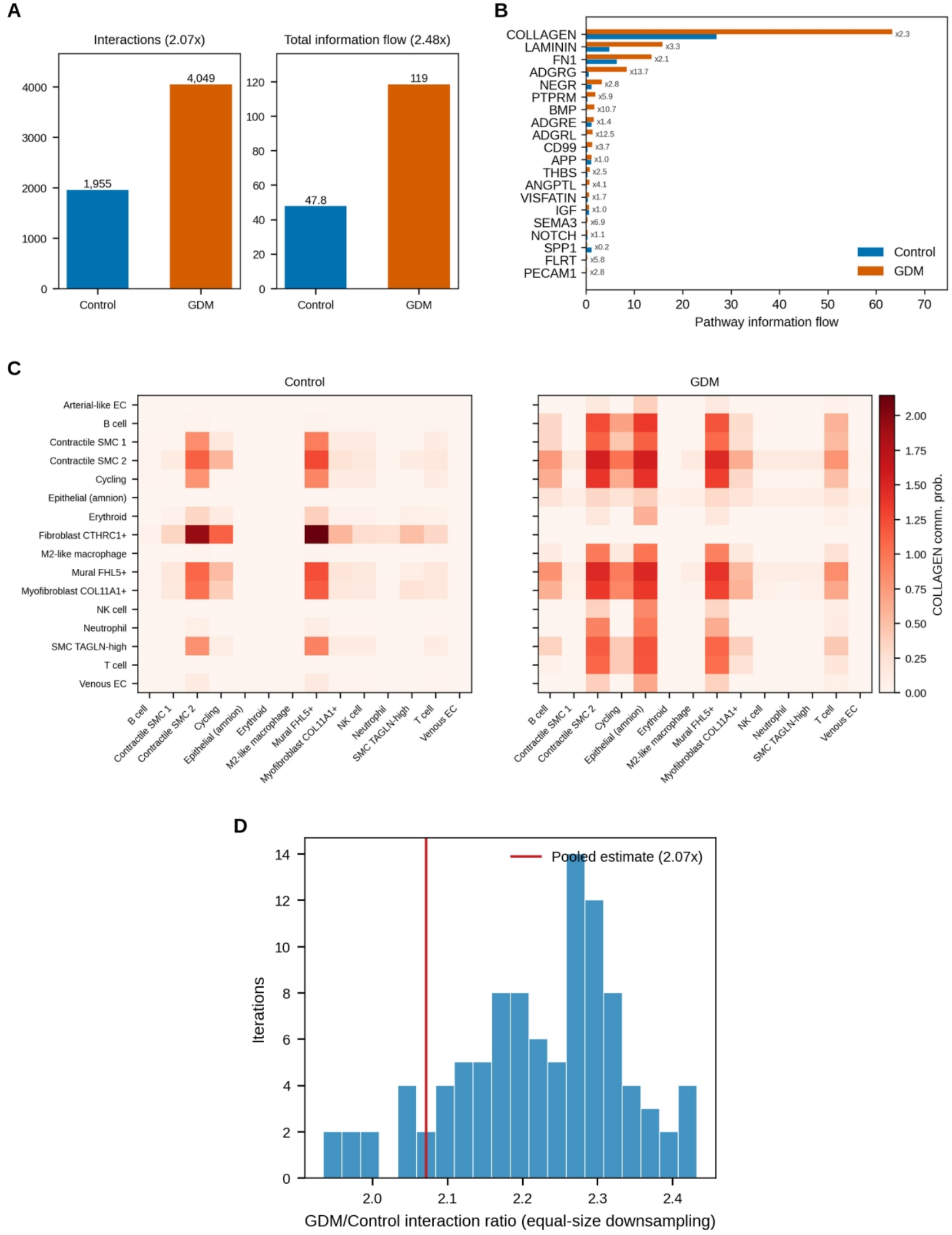
Cell–cell communication rewiring in GDM. (A) Inferred interaction count and total information flow by group. (B) Pathway-level information flow by group (top 20 pathways); labels give GDM:Control ratios. (C) COLLAGEN sender–receiver communication-probability heat maps by group. (D) Equal-size downsampling distributions (100 iterations) for interaction count, information flow and COLLAGEN flow ratios.

### 3.7. Human genetic context and external validation

Annotating the 300-gene responsive union with Open Targets genetic-association scores connected several responsive genes to relevant traits (Table S8; Fig. S3). TCF7L2, induced in GDM macrophages, carries strong genetic associations with type 2 diabetes and related metabolic traits, with a reported association with gestational diabetes (score 0.857); SLC7A1, down-regulated in mural cells, is genetically associated with hypertensive disorders (0.923); and PDE3A, EBF1, RORA and FIGN carry cardiovascular or metabolic associations. gnomAD constraint metrics added a second layer of context: 56 of the 268 mappable responsive genes are loss-of-function constrained (LOEUF < 0.35), including 12 ribosomal-protein genes within the suppressed translation machinery (Table S8), consistent with the essentiality of the down-regulated program. These annotations connect the responsive program to established human trait loci, but they aggregate existing loci and do not constitute independent genetic evidence. Finally, the translational-suppression signature was not recapitulated in high-glucose-cultured HUVEC (E-MTAB-13959; 228 ribosomal and translation genes, median log2FC 0.000, Mann–Whitney P = 0.057); interpretations are considered in the Discussion.

## 4. Discussion

In this single-nucleus study of the human umbilical vein wall in recurrent GDM, the dominant disease signature was not a classic inflammatory or hypoxic program but a coordinated suppression of translational and ribosomal gene programs across smooth-muscle, macrophage and endothelial compartments. The signature was gene-family specific, robust to equal-depth downsampling and to exclusion of the chorioamnionitis-affected control, and robust in all but the mural compartment to exclusion of the PROM-affected control; COL11A1+ myofibroblasts were a consistent exception. Superimposed on this multicompartment response were compartment-specific programs: PDGFR-pathway activation and EMT de-enrichment in mural cells, an immunometabolic program in macrophages that includes the diabetes-risk gene TCF7L2, and a focused venous-endothelial response coupling asparaginase (ASPG) induction and TNFα–NFκB enrichment with suppressed amino-acid-deficiency (GCN2) response pathways. Inferred cell–cell communication roughly doubled, led by collagen, laminin and fibronectin pathways.

Translational suppression is a hallmark of the integrated stress response and of chronic nutrient limitation, and placenta studies in GDM report endoplasmic-reticulum stress and altered protein homeostasis [3, 7]. Our data extend this concept to the fetal vessel wall in situ. The combination of ASPG induction, which depletes extracellular asparagine, with down-regulation of the GCN2 amino-acid-deficiency response is notable: rather than an acute starvation reaction, the endothelium appears chronically adapted to amino-acid insufficiency, a state also suggested by down-regulation of the arginine transporter SLC7A1 in mural cells. The single non-responsive compartment, COL11A1+ myofibroblasts, may be metabolically distinct, possibly reflecting a matrix-secretory state with different translational control. These hypotheses are testable in spatial and functional follow-up work.

The venous endothelium showed the most consistent donor-level signal of any compartment. TNFRSF21 is a TNF-receptor superfamily member implicated in endothelial apoptosis and atherosclerotic inflammation, and its concordant elevation across all three GDM donors, together with TNFα–NFκB enrichment, supports low-grade endothelial inflammatory activation. The nomination of annexin A1 as the top mural-to-endothelium ligand is intriguing because ANXA1–FPR2 signaling is broadly anti-inflammatory and pro-resolving; its induction may represent a compensatory, protective feedback rather than a driver of injury. The near-doubling of inferred matrix-dominated communication is consistent with histological reports of Wharton’s-jelly matrix remodeling and umbilical vessel-wall alterations in GDM cords [26, 27] and nominates collagen and laminin crosstalk as a tissue-level remodeling axis.

The umbilical vein is the single conduit returning oxygenated, nutrient-rich blood from the placenta to the fetus, its wall perfused by blood that has just equilibrated with the diabetic intervillous space. Chronic suppression of translational programs in this conduit, together with low-grade endothelial TNF signaling, offers a cellular substrate for the altered umbilical vascular reactivity and Doppler indices reported in GDM [28, 29]. Because cord tissue is routinely accessible at delivery, vessel-wall molecular signatures, such as ASPG induction or a translational-suppression score, could in principle be developed into objective readouts of fetal metabolic exposure, complementing maternal glycemic indices that correlate imperfectly with neonatal outcomes.

That the translational program was not reproduced in high-glucose-cultured HUVEC admits three non-exclusive interpretations: the response may be an emergent property of the intact multicellular vessel wall, it may reflect group differences in tissue state or processing that short-term culture does not capture, or it may reflect differences between nuclear and whole-cell transcriptomes. These cannot be distinguished at the present sample size; the gene-family specificity and compartment selectivity of the signal (Fig. S4), and its persistence after donor exclusion in four of five responsive compartments, argue against a uniform technical artifact.

This study is hypothesis-generating by design: three donors per group, and a recurrent-GDM phenotype that is among the most metabolically severe, whose generalizability to milder, first-episode disease remains to be established. At this sample size, single-gene differential-expression calls are sensitive to model specification (the venous-endothelial genes, for example, did not remain significant under the contamination covariate), so we emphasize pathway-level and donor-concordant signals over individual genes. The assay profiled nuclei rather than whole cells: nuclear transcriptomes underrepresent cytoplasmic and mitochondrial transcripts, captured cell-type proportions need not match tissue composition, and pathway inferences for the translational machinery report on transcriptional regulation rather than cytoplasmic translation directly; likewise, nuclear abundance of secreted ligands (collagens, laminins, fibronectin, annexin A1) reports transcription rather than secreted protein, so communication and ligand-activity inferences are relative within-assay comparisons. These inferences are computational nominations awaiting tissue-level validation, and no protein-level or functional validation was performed.

In conclusion, GDM remodels the human umbilical vein wall through coordinated, multicompartment suppression of translational programs with superimposed compartment-specific inflammatory and matrix programs and a near-doubling of matrix-dominated intercellular communication. The TNFRSF21, ASPG and annexin A1 axes in and around the venous endothelium are prioritized candidates for tissue-level validation and as potential mechanistic links between maternal hyperglycemia and fetal vascular programming.

## Declarations

### Ethics approval and consent to participate

The study was approved by the Ethics Committee of The First Affiliated Hospital of Jinan University (Approval number: KY-2025-095). Written informed consent was obtained from all participants.

### Consent for publication

Not applicable.

### Availability of data and materials

Raw and processed single-nucleus RNA-seq data have been deposited in the Genome Sequence Archive for Human (GSA-Human; BioProject accession PRJCA078086) under controlled access. Processed count matrices, nucleus-level annotations and all analysis outputs are available from the corresponding author on reasonable request.

### Code availability

Analysis outputs and analysis code are available from the corresponding author on reasonable request.

## Competing interests

The authors declare no competing interests.

## Funding

This work was supported by the Guangzhou Science and Technology Plan Project (No. 2024B03J1289).

## Authors’ contributions

Yuran Zhu: Validation, Methodology, Investigation, Formal analysis.

Zhengmao Lin: Writing – original draft, Visualization.

Xiaoping Ruan: Writing – review & editing, Software, Data curation.

Ruiman Li: Methodology, Investigation.

Yiqiao Wang: Supervision, Project administration, Funding acquisition, Writing – review & editing.

Jia Liu: Methodology, Funding acquisition, Conceptualization.

All authors read and approved the final manuscript.

## Acknowledgements

We thank Prof. Weiguang Ou for his support in securing funding.

## Supplementary material

### Supplementary figure legends

**Fig. S1. Integration quality control.** (A) UMAP of all 67,546 quality-controlled nuclei before integration, colored by donor. (B) UMAP after Harmony integration, colored by donor; integration-quality scores are annotated (iLISI 1.08–2.88 across donors; cLISI 1.09 across cell types). (C) Harmony-integrated UMAP colored by study group. (D) Cell-type composition by donor as fraction of nuclei; no cell type differed significantly between groups (propeller, all FDR > 0.05).

**Fig. S2. Contamination-robustness and sensitivity analyses.** (A) Estimated ambient-RNA fraction by sample under the two correction models: decontX (mean of per-nucleus posterior estimates, 0.17–0.50) and SoupX (per-sample contamination fraction rho, 0.14–0.57). (B) Genome-wide Spearman concordance of differential-expression effect sizes (log2 fold change) between the primary analysis and three perturbations: exclusion of the chorioamnionitis- and obesity-affected control NSS02, addition of a per-sample contamination covariate, and equal-depth downsampling. (C) Leave-one-sample-out stability: for each cell type, the number of differentially expressed genes whose direction was retained in all leave-out runs (390 of 391 calls overall). (D) Cross-correction concordance in venous EC: decontX versus SoupX log2 fold changes for the 17,017 genes tested under both corrections (Spearman ρ = 0.78). The key venous-EC genes ASPG and TNFRSF21, the hemoglobin gene HBG1 and genes reaching FDR significance only under SoupX are labeled.

**Fig. S3. Human genetic context of the responsive program.** (A) Loss-of-function constraint (gnomAD v4 LOEUF) across the 268 mappable genes of the 300-gene responsive union; the dashed line marks the conventional constraint threshold (LOEUF 0.35; 56 genes constrained). (B) Open Targets genetic-association scores for selected responsive genes against metabolic and cardiovascular traits.

**Fig. S4. Ribosomal-fraction, gene-family and ribosomal-gene fold-change-distribution audits.** (A) Per-nucleus ribosomal fraction (percentage of UMIs derived from ribosomal-protein genes) by sample. (B) Ribosomal fraction at the differential-expression input level (pseudobulk decontaminated counts) for the six major compartments; group distributions overlap in every compartment (mural-cell medians 0.839% control versus 0.844% GDM). (C) Gene-family control: median log2 fold change of six gene families in mural FHL5+ cells, myofibroblasts and M2-like macrophages; long non-coding RNAs shift upward and mitochondrial transcripts are unchanged in the same pseudobulks, excluding a uniform compositional shift. (D) Per-compartment distributions of ribosomal-protein gene log2 fold changes, annotated with the median and the percentage of down-regulated genes; the suppression is carried by a leading-edge subset, so the median ribosomal gene can fall while the family’s aggregate mass fraction stays constant (panel B).

**Supplementary tables.** Table S1, sample quality control and technical covariates; Table S2, cell-type markers; Table S3, per-cell-type differential-expression results (including the SoupX-corrected venous-EC comparison); Table S4, sensitivity analyses (NSS02 exclusion, leave-one-sample-out, contamination covariate, equal-depth, SoupX cross-correction concordance, pseudobulk ribosomal fractions, gene-family control, donor-exclusion gene-set enrichment); Table S5, per-cell-type gene-set enrichment; Table S6, cell–cell communication results; Table S7, ligand-activity results; Table S8, human genetic context (Open Targets and gnomAD); Table S9, supplementary index.

## Notes

### Competing Interest Statement

The authors have declared no competing interest.

