## Supplementary figures and images for "Single-nucleus RNA sequencing of the human umbilical vein wall reveals coordinated suppression of translational programs in gestational diabetes"

### Supplementary figure 1

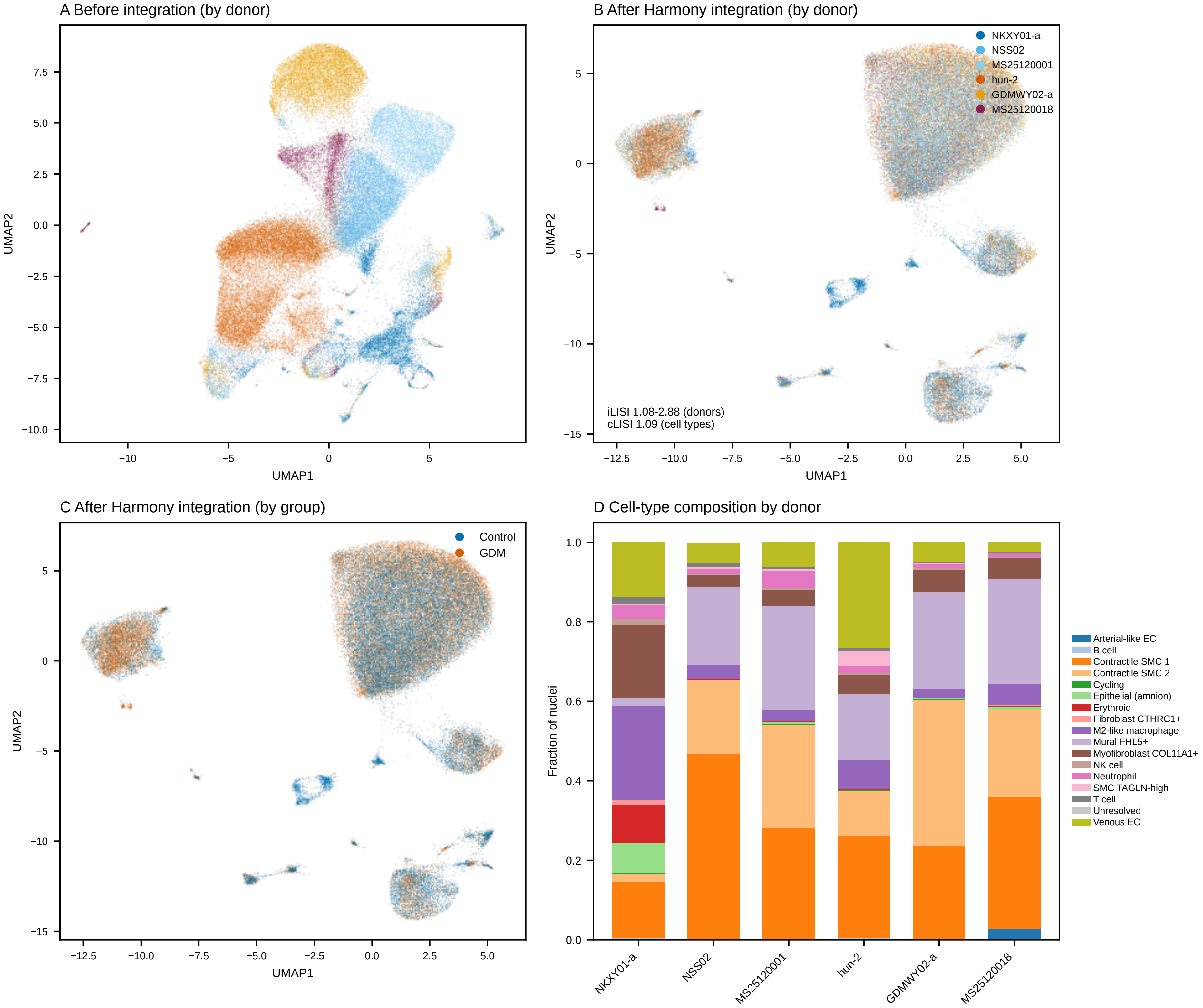

A Before integration (by donor)
UMAP2
7.5
5.0
2.5
0.0
−2.5
−5.0
−7.5
−10.0
−10
−5
0
5
UMAP1

B After Harmony integration (by donor)
NKXY01-a
NSS02
MS25120001
hun-2
GDMWY02-a
MS25120018
UMAP2
5
0
−5
−10
−15
iLISI 1.08-2.88 (donors)
cLISI 1.09 (cell types)
−12.5
−10.0
−7.5
−5.0
−2.5
0.0
2.5
5.0
UMAP1

C After Harmony integration (by group)
Control
GDM
UMAP2
5
0
−5
−10
−15
−12.5
−10.0
−7.5
−5.0
−2.5
0.0
2.5
5.0
UMAP1

D Cell-type composition by donor
Fraction of nuclei
1.0
0.8
0.6
0.4
0.2
0.0
NKXY01-a
NSS02
MS25120001
hun-2
GDMWY02-a
MS25120018
Arterial-like EC
B cell
Contractile SMC 1
Contractile SMC 2
Cycling
Epithelial (amnion)
Erythroid
Fibroblast CTHRC1+
M2-like macrophage
Mural FHL5+
Myofibroblast COL11A1+
NK cell
Neutrophil
SMC TAGLN-high
T cell
Unresolved
Venous EC

### Supplementary figure 2

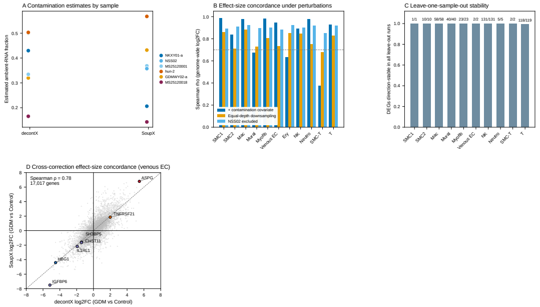

A Contamination estimates by sample
Estimated ambient-RNA fraction
0.5
0.4
0.3
0.2
decontX
SoupX
NKXY01-a
NSS02
MS25120001
hun-2
GDMWY02-a
MS25120018
B Effect-size concordance under perturbations
Spearman rho (genome-wide log2FC)
1.0
0.8
0.6
0.4
0.2
0.0
+ contamination covariate
Equal-depth downsampling
NSS02 excluded
SMC1
SMC2
Mac
Mural
Myofib
Venous EC
Ery
NK
Neutro
SMC-T
T
C Leave-one-sample-out stability
DEGs direction-stable in all leave-out runs
1.0
0.8
0.6
0.4
0.2
0.0
1/1
10/10
58/58
40/40
23/23
2/2
131/131
5/5
2/2
118/119
SMC1
SMC2
Mac
Mural
Myofib
Venous EC
NK
Neutro
SMC-T
T
D Cross-correction effect-size concordance (venous EC)
Spearman ρ = 0.78
17,017 genes
SoupX log2FC (GDM vs Control)
8
6
4
2
0
−2
−4
−6
−8
ASPG
TNFRSF21
SH3BP5
CHST11
IL1RL1
HBG1
IGFBP6
−8
−6
−4
−2
0
2
4
6
8
decontX log2FC (GDM vs Control)

### Supplementary figure 3

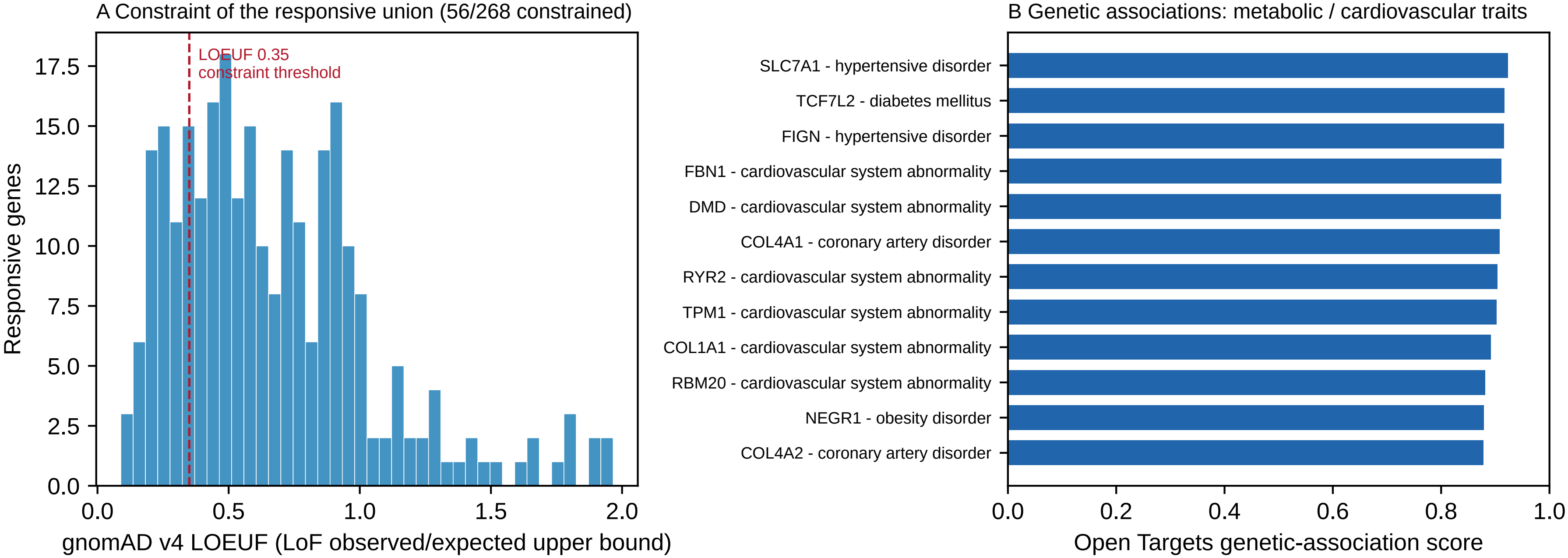

A Constraint of the responsive union (56/268 constrained)
LOEUF 0.35
constraint threshold
Responsive genes
0.0
2.5
5.0
7.5
10.0
12.5
15.0
17.5
0.0
0.5
1.0
1.5
2.0
gnomAD v4 LOEUF (LoF observed/expected upper bound)
B Genetic associations: metabolic / cardiovascular traits
SLC7A1 - hypertensive disorder
TCF7L2 - diabetes mellitus
FIGN - hypertensive disorder
FBN1 - cardiovascular system abnormality
DMD - cardiovascular system abnormality
COL4A1 - coronary artery disorder
RYR2 - cardiovascular system abnormality
TPM1 - cardiovascular system abnormality
COL1A1 - cardiovascular system abnormality
RBM20 - cardiovascular system abnormality
NEGR1 - obesity disorder
COL4A2 - coronary artery disorder
0.0
0.2
0.4
0.6
0.8
1.0
Open Targets genetic-association score

### Supplementary figure 4

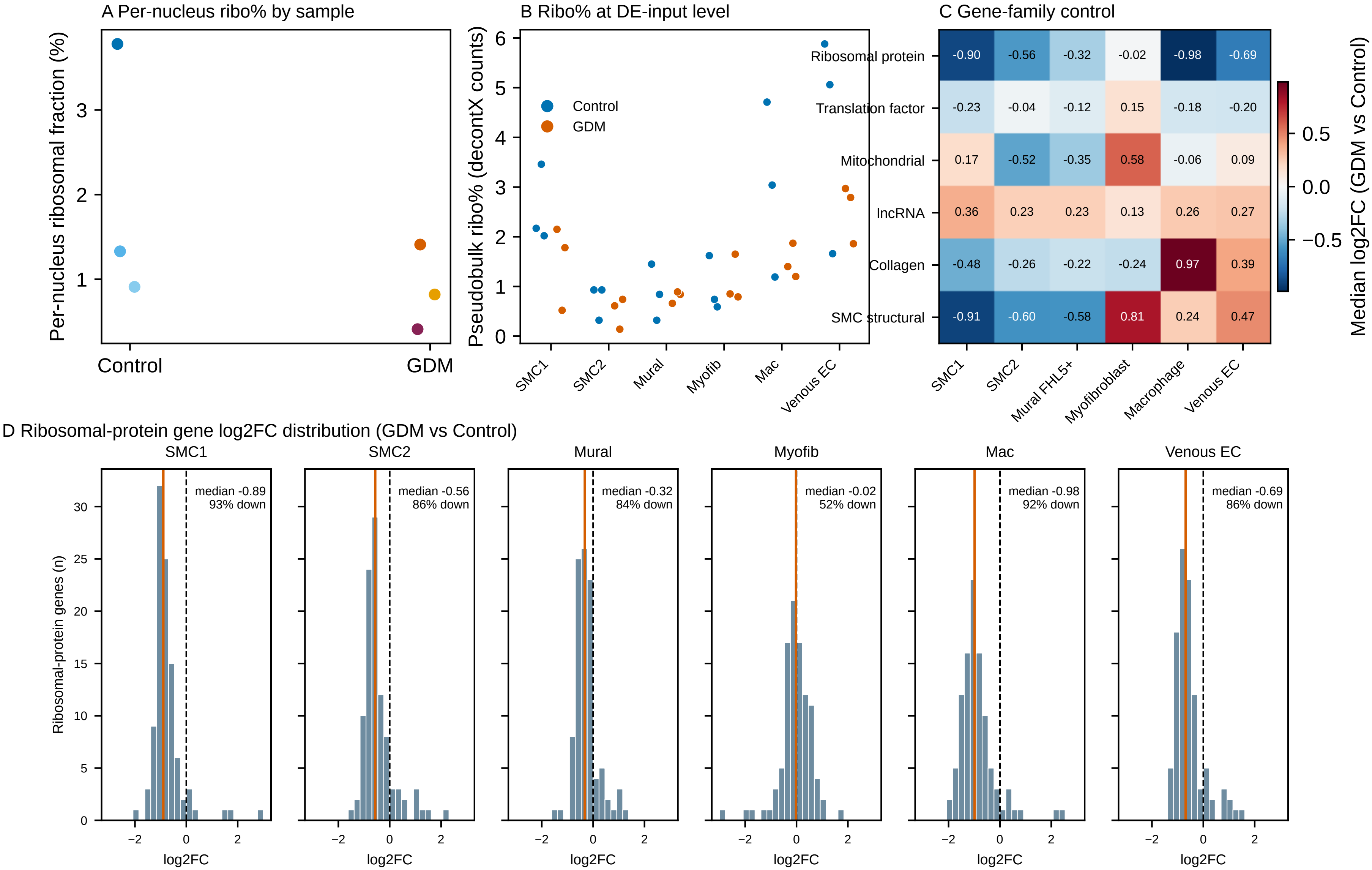

A Per-nucleus ribo% by sample
Per-nucleus ribosomal fraction (%)
3
2
1
Control
GDM
B Ribo% at DE-input level
Pseudobulk ribo% (decontX counts)
6
5
4
3
2
1
0
Control
GDM
SMC1
SMC2
Mural
Myofib
Mac
Venous EC
C Gene-family control
Ribosomal protein -0.90 -0.56 -0.32 -0.02 -0.98 -0.69
Translation factor -0.23 -0.04 -0.12 0.15 -0.18 -0.20
Mitochondrial 0.17 -0.52 -0.35 0.58 -0.06 0.09
lncRNA 0.36 0.23 0.23 0.13 0.26 0.27
Collagen -0.48 -0.26 -0.22 -0.24 0.97 0.39
SMC structural -0.91 -0.60 -0.58 0.81 0.24 0.47
SMC1
SMC2
Mural FHL5+
Myofibroblast
Macrophage
Venous EC
0.5
0.0
−0.5
Median log2FC (GDM vs Control)
D Ribosomal-protein gene log2FC distribution (GDM vs Control)
Ribosomal-protein genes (n)
30
25
20
15
10
5
0
SMC1
median -0.89
93% down
−2 0 2
log2FC
SMC2
median -0.56
86% down
−2 0 2
log2FC
Mural
median -0.32
84% down
−2 0 2
log2FC
Myofib
median -0.02
52% down
−2 0 2
log2FC
Mac
median -0.98
92% down
−2 0 2
log2FC
Venous EC
median -0.69
86% down
−2 0 2
log2FC
